# Myeloid TREM2 links lipid handling to lesion containment and recovery after spinal cord injury

**DOI:** 10.64898/2026.12.07.771993

**Authors:** Kristina A. Kigerl, Tana S. Pottorf, Andrew Drozd, Faith H. Brennan, Weston Misel, Qi Guo, John C. Gensel, Jodie C.E. Hall, Xiaokui Mo, Qin Ma, Phillip G. Popovich

## Abstract

TREM2 is a lipid-sensing receptor that regulates myeloid cell responses to tissue injury and metabolic stress. Although TREM2-dependent lipid-processing programs have been implicated in neurodegenerative disease, whether TREM2 coordinates myeloid responses to traumatic spinal cord injury (SCI) remains unknown. Here, we show that SCI increases TREM2 expression at the lesion epicenter, and that TREM2-dependent signaling is required for optimal lesion containment and neurological recovery. Using *Trem2*-deficient mice, bone marrow chimeras, bulk RNA sequencing, and single-cell transcriptomic analyses, we show that TREM2 is required for induction of an injury-associated lipid-processing myeloid program that promotes lesion containment and neurological recovery after SCI. Comparative bulk RNA-sequencing of injured spinal cords from wild-type and *Trem2*^KO^ mice identified a lesion-level TREM2-associated transcriptional signature enriched for phagocytosis, myeloid cell activation, and lipid processing pathways. Single-cell RNA sequencing localized high *Trem2* expression to discrete lipid-processing microglia and monocyte-derived macrophage (MDM) subsets, implicating these cell populations as likely cellular sources of the bulk lesion signature. Restoring TREM2 in either microglia or MDMs reduced lesion pathology and improved neurological outcomes in *Trem2*^KO^ mice, identifying TREM2 as a myeloid regulator that links lipid-associated repair programs to lesion containment and functional recovery after SCI.

## INTRODUCTION

Triggering Receptor Expressed on Myeloid cells 2 (TREM2) is a transmembrane lipid-sensing receptor that regulates macrophage functions (Neumann and Takahashi, 2007; Nugent et al., 2020; Y. Wang et al., 2015). In the Central Nervous System (CNS), TREM2 is expressed primarily by microglia, whereas peripheral expression occurs in monocytes, tissue-resident macrophages, dendritic cells, and osteoclasts (Colonna, 2023; Pottorf et al., 2025). TREM2 signals through DNAX activation protein of 12 kDa (DAP12/TYROBP) to activate Src/Syk kinases, PLCγ2, calcium-dependent pathways, PKC, and downstream NFκB, p38, ERK1/2, and JNK signaling (Magno et al., 2021; Colonna, 2023; Pottorf et al., 2025). By linking lipid sensing to pathways that regulate phagocytosis, metabolism, survival, and inflammation, TREM2 controls myeloid adaptation to tissue injury.

Defects in TREM2 signaling are associated with neurodegenerative disease (Neumann and Takahashi, 2007). Several genetic variants of *TREM2* increase susceptibility to late-onset Alzheimer’s disease; similarly, loss-of-function mutations in *TREM2* or associated signaling proteins cause Nasu-Hakola disease, a rare disorder characterized by early-onset dementia, excessive microglial activation, and recurrent bone fractures (Paloneva et al., 1993; Paloneva et al., 2002; Paloneva et al., 2003; Xing et al., 2015; Zhou et al., 2023).

TREM2 also regulates specialized myeloid states that emerge in lipid-rich pathological environments. In Alzheimer’s disease and other neurodegenerative disorders, TREM2 promotes a transcriptional state enriched for lipid metabolism, phagocytosis, lysosomal function, and tissue remodeling genes, including *Apoe, Lpl, Tyrobp, Clec7a,* and *Cst7* (Deczkowska et al., 2018; Cheng and Ho, 2025). TREM2-dependent lipid-associated macrophages (LAMs) have also been identified in obesity and chronic metabolic disease, suggesting that TREM2 coordinates conserved myeloid adaptation to excess lipid burden (Jaitin et al., 2019). These findings position TREM2 as a regulator of metabolic adaptation and tissue remodeling, not simply immune activation.

Beyond neurodegeneration, *Trem2* deficiency is linked with worse outcomes after stroke and traumatic brain injury (Wu et al., 2017; Chen et al., 2020; Yan et al., 2022). TREM2 effects after traumatic CNS injury appear to be context-dependent, and likely vary by timing, cellular source, and injury environment (Jay et al., 2017; Konishi and Kiyama, 2018; Pottorf et al., 2025; Pottorf et al., 2026). Mechanistically, disease-associated TREM2 variants impair binding of APOE and other lipid ligands, while *Trem2* deficiency disrupts transcriptional programs required for lipid metabolism, cholesterol transport, and debris processing in demyelinating lesions (Atagi et al., 2015; Wang et al., 2016; Sudom et al., 2018; Nugent et al., 2020). These observations suggest that TREM2 coordinates myeloid adaptation to CNS environments enriched in extracellular lipids and cellular debris.

Spinal cord injury (SCI) elicits a rapid and sustained intraspinal macrophage response composed of resident microglia and monocyte-derived macrophages (MDMs). These cells dominate the lesion during the acute post-injury period then persist indefinitely (Popovich et al., 1999; Sroga et al., 2003; Kigerl et al., 2006). Although both cell populations phagocytose myelin and cellular debris after SCI (Greenhalgh and David, 2014), debris clearance from the lesion site is inefficient and incomplete (Becerra et al., 1995; Sun et al., 2010; Ek et al., 2012; Wang et al., 2015b). Lesion-associated CNS macrophages consequently acquire a “foam cell” phenotype resembling lipid-laden macrophages in atherosclerotic plaques (Guo et al., 2016; Zhu et al., 2017). Within this lipid-enriched environment of of degenerating myelin, oligodendrocytes, and damaged or dying cells, *Trem2* expression increases markedly in lesion-associated myeloid cells (Brennan et al., 2022; Gao et al., 2023; Pottorf et al., 2025; Zhao et al., 2025; Pottorf et al., 2026). Whether TREM2 simply marks phagocytic myeloid cells or actively coordinates lipid-adaptive myeloid cell programs that shape lesion containment, tissue preservation, and functional recovery is unknown.

Here, we identify TREM2 as a key regulator of lipid-adaptive myeloid responses at the SCI lesion epicenter. Global *Trem2* deficiency disrupted inflammatory and astroglial organization, exacerbated lesion pathology, reduced tissue sparing, and impaired spontaneous locomotor recovery. Bone marrow chimera experiments further showed that TREM2 expression in either microglia or MDMs improved recovery, with MDM-associated TREM2 providing especially strong protection against lesion expansion.

Integrated bulk and single-cell RNA sequencing (scRNA-seq), lipid-droplet analyses, and chimera rescue experiments implicated lipid-processing and phagocytosis-associated myeloid programs as candidate mechanisms linking TREM2 to lesion containment and repair. Together, these findings establish that TREM2 does more than mark phagocytic myeloid cells after SCI: it coordinates injury-induced myeloid programs that connect lipid sensing and processing with tissue preservation and neurological recovery.

## METHODS

### Animals and spinal cord injury

*Trem2*^KO^ mice (Turnbull et al., 2006) and wild-type littermate controls were maintained in an Ohio State University ULAR-accredited vivarium. All surgical and post-operative care procedures were performed in accordance with The Ohio State University Institutional Animal Care and Use Committee. Male and female *Trem2*^KO^ or wild-type mice (20-35g; ages 10-16 weeks; 6-week-old mice were used in the radiation bone marrow chimera study due to the 8-week reconstitution window) were anesthetized with an i.p. cocktail of ketamine (80 mg/kg)/xylazine (10 mg/kg), after which a partial laminectomy was performed at thoracic spinal level T9. A subset of these mice received a moderate spinal contusion injury (60kdyn) using the Infinite Horizons injury device. The remaining mice served as sham-injury controls. Post-operatively, animals were hydrated with 2 mL Ringer’s solution (s.c.) and were given prophylactic antibiotics (0.1 mL Gentacin/s.c.) for 5 days. Bladders were voided manually at least twice daily for the duration of the study.

### Tissue processing

At designated times post-injury, mice were anesthetized and then perfused intracardially with 100 ml of 0.1M PBS (pH 7.4) followed by 100 ml of 4% paraformaldehyde (PF). Perfused spinal cords were post-fixed via immersion in 4% PF for 2 hours. Fixed tissues were rinsed and stored overnight at 4°C in 0.2M PB, then cryoprotected in 30% sucrose for 48 hours. Spinal cords were blocked into 1 cm segments centered on the impact site, then were embedded in OCT (VWR International). Serial cross-sections (10 µm) were cut through each block using a Microm cryostat (HM 505 E), then were collected on SuperFrost Plus slides (Fisher Scientific, Fair Lawn, NJ) and stored at -20°C.

### Quantitative analysis of spared myelin and immunohistochemistry

Eriochrome cyanine (EC) staining was used to visualize myelin. Frozen sections cut through the rostro-caudal extent of the lesion were incubated in EC for 30 min at 20°C, washed in dH_2_O, then differentiated in 5% iron alum, then borax-ferricyanide for 5–10 min. The injury epicenter was defined visually as the spinal cord section with the smallest visible rim of spared myelin. That section and those immediately rostral/caudal were analyzed from each animal/group and then averaged. To calculate the area of spared myelin and lesion volume, digital images of equidistant EC-stained sections spanning the injury epicenter were captured using a Zeiss Axioplan 2 Imaging microscope. A point grid of known area was overlaid with random orientation onto printed digital images, and myelin sparing was calculated according to the Cavalieri method using the formula: (*V = T· a/p·* Σ*p*) where T equals the distance between sections, a/p equals the calculated area per point, and nåp equals the sum of points counted across all sections (Kigerl et al., 2006). Experimenters were blinded to genotype during analysis.

For immunohistochemistry, sections were overlaid with blocking serum or 4% BSA/PBS for 1 h at 4°C, then the primary antibody was incubated overnight at 4°C in humidified chambers. The next day, sections were rinsed 3x with 0.1M PBS (pH 7.6), and the secondary antibody (biotinylated for DAB or AF488/AF546 for fluorescence) was incubated overnight at 4°C. For DAB development, labeled sections were incubated in 6% H2O2/methanol for 15 min to quench endogenous peroxidases. Bound antibody was visualized using Elite-ABC reagent (Vector Laboratories, Burlingame CA) and DAB as a substrate (Vector Laboratories, Burlingame CA). Labeled sections were dehydrated through ascending alcohols, cleared in xylene, then cover-slipped with Permount (Fisher Scientific, Fair Lawn, NJ). For hematoxylin/eosin (H&E) staining, slides were incubated in hematoxylin for 3-5 min, rinsed in tap water for 5 min, and then placed in eosin for 30 s. Slides were rinsed with tap water, dehydrated, and cover-slipped with Permount. Oil red O staining slides were washed with tap water for 3-5 min, then incubated in 70% EtOH for 3-5 min. ORO solution (1%) was warmed to 60°C, and slides were incubated for 30 min. Afterward, slides were rinsed with 70% EtOH for 5 seconds, washed with distilled water, and cover-slipped with Immu-mount.

Microglia/macrophage activation was quantified using image analysis as described previously (Kigerl et al., 2006). Sections labeled with CD11b (Mac-1; Serotec, MCA74G; rat; 1:500) were digitized using an Axiovision 4.8 image analysis software (Zeiss) and analyzed using ImageJ. Three sections per animal (n=6 animal per group) were analyzed and averaged. Within each section, areas of positive immunoreactivity were expressed relative to the total sample area. For GFAP (Dako Z0334, rabbit, 1:5000) and TREM2 (R&D Systems AF1729; 1:50, sheep) analysis, sections were digitized using Axiovision 4.8 image analysis software (Zeiss) and analyzed using ImageJ. Proportional area of GFAP immunoreactivity was measured in equivalent areas of ventral and lateral white matter for each animal. Sections labeled with ADFP (Perilipin2) (Invitrogen; PA1-16972; rabbit; 1:500) and F4/80 (Serotec; MCA497; rat; 1:500) were digitized using Axiovision 4.8 image analysis software (Zeiss) and analyzed using ImageJ. Three sections per animal (n=3 animals per group) were analyzed and averaged. Within each section, areas of positive immunoreactivity for F4/80 were quantified and then used as a mask to identify ADFP located within F4/80+ macrophages. Thereafter, only areas of positive immunoreactivity for ADFP within F4/80+ macrophages were quantified. Oil Red O proportional area was measured as the area of positive staining, expressed as a fraction of the entire cross-sectional area. Sections labeled with Experimenters were blinded to genotype during analysis.

### Immunohistochemical reagents

| **Antigen** | **Host, dilution** | **Vendor, catalog number** | **RRID** |
|---|---|---|---|
| Mac-1 | Rat, 1:500 | Bio-Rad Serotec; MCA74G | AB_321293 |
| Iba-1 | Rabbit, 1:2000 | Wako; 019-19741 | AB_839504 |
| GFAP | Rabbit, 1:5000 | Agilent Dako Z033429-2 | AB_10013382 |
| TREM2 | Sheep, 1:50 | R&D Systems, AF1729 | AB_354956 |
| F4/80 | Rat, 1:500 | Bio-Rad Serotec; MCA497 | AB_2335599 |
| PLIN2 (ADFP/ADRP) | Rabbit, 1:500 | Invitrogen; PA1-16972 | AB_2223607 |
| BODIPY | 500µg/µL in 90%DMSO/10% PBS | Invitrogen; D3922 | n/a |
| Eriochrome cyanine | 10g/L in H<sub>2</sub>O | Millipore Sigma 1.03164 | n/a |
| Oil Red O | 1% in 70% EtOH | Sigma-Aldrich 00625 | n/a |
| Eosin | n/a | Surgipath, 3801602 | n/a |
| Hematoxylin | n/a | Surgipath IS 560 | n/a |

### Flow Cytometry

At 7 days post-injury (dpi), mice were terminally anesthetized as previously described and intracardially perfused with 100 mL of 0.1 M PBS (pH 7.4). Isolated spinal cords were immediately placed in cold 0.1 M PBS. Spinal cord tissue was dissociated with a modified protocol for the Miltenyi Adult Brain Dissociation Kit (130-107-677). Briefly, spinal cord tissue was enzymatically dissociated, resuspended in Hanks’ Balanced Salt Solution (HBSS), and strained through a 70µm Smart Strainer. The cell suspension was centrifuged at 300Xg for 10min at 4 °C. After discarding the supernatant, the pellet was processed for debris removal and recentrifuged. After discarding the supernatant, cells were then resuspended in staining buffer and incubated with 1µL Fc block for 15 mins at 4 °C to block Fc receptors. After blocking, cells were stained with an antibody master mix of primary antibodies necessary to identify spinal cord macrophage populations. Primary antibodies included CD45 (BD Horizon cat #563709), CD11b (BD Horizon cat #552850), Ly6G (BD Horizon cat #560600), all at 1:100 with 1µL live/dead Zombie dye per sample. After 30 mins, cells were washed with flow buffer, centrifuged (400 x g for 7m at 4°C), and finally resuspended in flow fix buffer (0.5% PFA). Fluorosphere counting beads (50 µL per sample; BD Liquid Counting Beads, #335925) were added to quantify absolute cell numbers. Appropriate unstained and isotype controls were used to determine background autofluorescence, along with single-stained beads as compensation controls. Compensation was applied to remove spectral overlap, and isotype controls were used to define the gating strategy. Cells were analyzed using a BD LSRFortessa flow cytometer, FACSDiva, and FlowJo software. FSC-A versus SSC-A was used to exclude debris, and doublets were excluded using FSC-H versus FSC-W plots. Dead cells were identified using the Zombie Aqua Viability Kit as per the manufacturer’s instructions (BioLegend Cat #423102) and excluded from final analyses. Gating strategy can be found in Supplemental Figure 1.

### Analysis of locomotor function

Open-field locomotor function was assessed using the Basso Mouse Scale for Locomotion (BMS)(Basso et al., 2006) at 1, 3, 7, 14, 21, 28, 35, and 42 dpi. Two experimenters, blinded to genotype, assessed locomotor scores for mice at 4 min in the open field. Scores were tallied for each hind paw and then averaged to obtain a single score per animal.

### Bone marrow chimeras

Wild-type (WT) or *Trem2*^KO^ recipient mice were exposed to 5Gy of whole-body x-irradiation, after which they received intravenous injections of 10 x 10^6^ bone marrow cells obtained from either WT or *Trem2*^KO^ mice. Recipients (n=6-8 per group) were maintained in sterile housing and received prophylactic Ringer’s solution (subcutaneously) for 1 week and acidified water supplemented with antibiotics (Baytril; 20 mg/L) for 1 month. Eight weeks later, the mice were ready for use in SCI experiments. We have previously demonstrated that the 5Gy irradiation dose causes minimal repopulation of microglia in the spinal cord, while still maintaining high levels of reconstitution by donor cells (Donnelly et al., 2011). TREM2 immunohistochemistry was used to determine the efficiency of bone marrow reconstitution. Two animals (out of a total group size of n=7) were excluded from the WT-KO group after determining that the level of TREM2 staining in the lesion site was comparable to that of KO-KO, showing that reconstitution of the bone marrow with wild-type cells was not achieved.

### Bulk RNA sequencing

In a separate cohort, WT or *Trem2*^KO^ female mice (*n* = 3-4 per group) received either a T9 laminectomy (sham) or 75 kDyne T9 contusion SCI. Mice were euthanized with 1.5x the surgical dose of ketamine and xylazine, then perfused transcardially with DEPC buffer until the liver and blood were cleared. A 1 cm piece of spinal cord (centered on the T9 laminectomy site) was quickly dissected and homogenized in 1 mL of TRIzol reagent (ThermoFisher). RNA was extracted according to the manufacturer’s instructions. Briefly, the tissue lysate was centrifuged at 4 °C for 5 mins at 12,000 g. The supernatant was incubated for 5 min to dissociate nucleoproteins. Samples were incubated with 0.2 mL of chloroform for 2.5 min, then shaken vigorously for 15 s. Samples were centrifuged at 4 °C for 15 min at 12 000 g. The aqueous phase was collected and mixed with 0.5 mL of isopropanol and 2 ul of glycogen, then stored at −20 °C. Samples were centrifuged (4 °C, 5 min, 12,000 g), and the pellet was resuspended in 75% ethanol. The sample was vortexed, centrifuged (4 °C, 5 min, 7500 g), the supernatant was removed, and the pellet was dried for 5–10 min. The pellet was resuspended in 20 μl RNAse-free water and warmed to 55 °C. RNA yield was determined using a NanoDrop. RNA was purified using the QIAGEN RNeasy spin column steps according to the manufacturer’s instructions. RNA quality and final yield were then measured using an RNA 6000 NanoAssay by Chip. Samples with RIN > 7 were included for analysis (average RIN = 8.6). Samples were stored at −80 °C until sequencing.

#### Sequencing and analysis

RNA-seq was carried out by the UCLA Technology Center for Genomics and Bioinformatics. In brief, the library was prepared using Nugen Ovation RNA Ultra Low Input (500 pg) + Kapa Hyper. The quantity and quality of cDNA were assessed using an Agilent 2100 Expert High Sensitivity DNA Assay. cDNA samples were sequenced at UCLA Technology Center for Genomics and Bioinformatics. Reads were aligned to the mouse GRCm38 reference genome using STAR (v.2.4.0). Read counts for RefSeq genes (mm10) were generated by HTSeq v.0.6.1. Low-count genes were filtered, and fragments per kilobase per million mapped reads (FPKM) values were generated. In total, 17,939 genes were identified. Differentially expressed genes (DEGs) were identified using the DESeq2 package in the Integrated RNA-seq data analyst and Interpretation System (IRIS-EDA)(Monier et al., 2019). Significantly increased or decreased genes had an FDR-adjusted p-value of <0.05 and a Log2FC cutoff of < −1.0 (decreased) or >1.0 (increased) (https://bmbls.bmi.osumc.edu/IRIS/). GO analysis and statistical overrepresentation analysis were performed on DEGs using Panther Classification System (http://pantherdb.org/) using PANTHER GO-Slim Biological Process, Molecular Function, and Cellular Component tests. GO pathways were considered significantly enriched when the FDR p-value was >0.05. To examine the transcriptional regulation underlying gene expression changes, transcription factor (TF) enrichment analysis was performed using ChIP-X Enrichment Analysis 3 (ChEA3). The input query consisted of differentially expressed genes (DEGs). ChEA3 evaluates TF-target gene sets compiled across six reference libraries: binding evidence from ChIP-seq datasets (ENCODE, ReMap, and literature publications), co-expression networks (GTEx and ARCHS4), TF-gene co-occurrence signatures from Enrichr, and single-TF perturbation experiments. TF rankings were integrated using the ChEA3 Mean Rank score, which averages normalized TF ranks across all six libraries.

### Single-cell RNA sequencing

Data were generated using the original dataset published in Brennan *et al*. (2022; GSE196928). Briefly, in Brennan 2022, C57BL/6 mice received either a T9 laminectomy (sham) or 75 kDyne T9 contusion SCI, and tissues were collected at 7 or 28 dpi. Samples from 3-4 mice in the same group were pooled to yield data representative of the group.

#### Analysis of Trem2 expression in microglia, monocytes, and monocyte-derived macrophages

From the above dataset (Brennan et al., (2022; GSE196928) data processing and visualization were performed in R (v4.4.0) using Seurat (v5.3.0). Seurat objects were generated from raw counts and processed by normalization, scaling, and integration following the workflow described by Brennan *et al*. (2022). Cell populations were visualized on the Uniform Manifold Approximation and Projection (UMAP) embedding using the Seurat DimPlot function and labeled according to the provided cell-type annotations. *Trem2* expression was evaluated in microglia, monocytes, and monocyte-derived macrophages (MDMs) at sham, seven, and 28 days post-injury. Cell identities were based on the original annotations provided by Brennan *et al*. (2022), in which microglia, monocytes, and MDMs were defined based on cluster-specific transcriptional profiles and canonical myeloid markers. *Trem2* expression distributions were visualized using the Seurat VlnPlot function. For each cell type and time point, cell number, mean and median *Trem2* expression, and the percentage of *Trem2*-positive cells were calculated. *Trem2*-positive cells were defined as cells with normalized *Trem2* expression > 0.

### Statistical analysis and blinding

Statistical analysis for bulk RNA-seq and scRNA-seq are described above. Behavioral analysis (BMS scores) was done by fitting a mixed model as implemented in GraphPad Prism 9.5.1. This mixed model uses a compound symmetry covariance matrix and is fit using Restricted Maximum Likelihood (REML). All other statistical analyses and data visualization were done using GraphPad Prism (v9.5.1) with p-values <0.05 indicating significance. A two-tailed Student’s t-test was used for comparison of 2 groups at a single time point. One-way ANOVA or Two-way ANOVA with Bonferroni post-hoc tests were used for analysis of multiple groups (n≥ 3) with a single variable or multiple groups (n≥ 3) with two variables. Linear regression analysis was used to compare behavioral scores or TREM2 expression with lesion pathology outcomes measures. Chi-square test was used for contingency analysis of coordination. All data are shown as mean ± SEM. Experimenters were blinded to the experimental group during behavioral testing and during histological analysis. For BMS testing, one experimenter knew the animal number that was being tested, but not the genotype. The other experimenter did not know the animal number that was being tested. Using this approach, both experimenters were blinded to the experimental group during testing. For histological analysis, the animal numbers were coded during tissue blocking and the code was not revealed until histological analysis was completed. All schematics were made using *Biorender.com*.

## RESULTS

### Spinal cord injury induces TREM2 in lesion-associated microglia and macrophages

In uninjured C57BL/6 wild-type (WT) spinal cord, TREM2 expression was low and largely restricted to microglia. Following SCI, TREM2 labeling increased markedly at the lesion epicenter and was concentrated in lesion-associated microglia and monocyte-derived macrophages (MDMs) within the lesion core (Fig. 1A-D). Quantification revealed a robust injury-induced increase in TREM2 expression that peaked at 7 dpi, coinciding with peak monocyte infiltration into the injured spinal cord (Mawhinney et al., 2012; Thawer et al., 2013), and remained elevated through at least 42 dpi (Fig. 1E). Although this antibody exhibited some non-specific background labeling (see Methods), both baseline and injury-induced TREM2 signal were absent in *Trem2*^KO^ tissue, confirming the specificity of the injury-associated labeling observed in WT spinal cord (Fig. 1C,D). *Trem2* deletion was independently validated in subsequent bone marrow chimera and RNA-sequencing experiments (Figs. 5 and 6). Together, these findings identify TREM2 as a robustly induced myeloid receptor expressed by lesion-associated CNS macrophages throughout both the acute and chronic phases of SCI.

**Figure 1.**
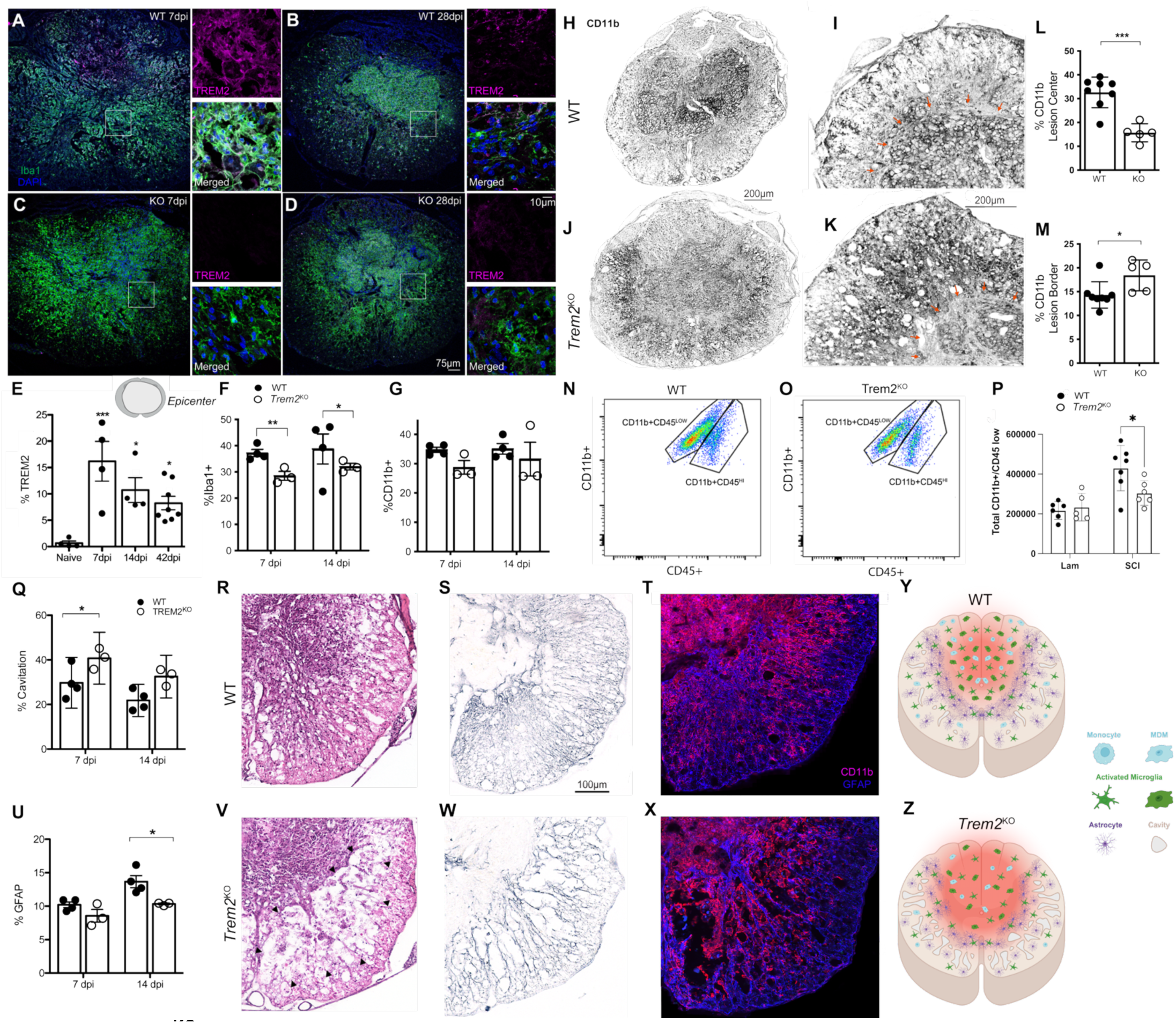
Trem2^KO^ mice exhibit reduced macrophage accumulation, increased cavity formation, and altered astroglial responses after SCI. (A-E) TREM2 expression is restricted to Iba1+ microglia and macrophages after spinal cord injury (SCI; Iba1, green; TREM2, magenta; DAPI, blue). TREM2 expression peaks at 7 days post-injury (dpi) but remains elevated through 42 dpi (E; ANOVA, *p* < 0.01; *n* = 4-8). Tissue from Trem2^KO^ mice confirms antibody specificity (C, D). (F, G) TREM2 deficiency delays recruitment of Iba1+ myeloid cells to the injury epicenter at 7 and 14 dpi (two-way ANOVA, *p* < 0.001; *n* = 3-4). (N-P) Flow cytometry confirms reduced microglial accumulation at the injury epicenter in Trem2^KO^ mice at 7 dpi (two-way ANOVA, *p* = 0.02; *n* = 5-7). Wild-type (WT) SCI mice also have significantly more microglia at the injury epicenter than WT laminectomy controls (P; * two-way ANOVA Šídák’s multiple comparisons test p<0.05). (H-M) At 42 dpi, TREM2 deficiency alters the CNS macrophage response to SCI, as assessed by CD11b immunoreactivity. Trem2^KO^ mice have fewer CD11b+ cells in the lesion center than WT mice (H-L; *t* test, *p* < 0.001; *n* = 5-8) but an increased CNS macrophage response at the lesion border (J, K, M; *t* test, *p* < 0.05; *n* = 5-8). (Q, R, V) At 7 dpi, Trem2^KO^ mice exhibit increased cavity formation compared with WT mice, as assessed by H&E staining (arrowheads in V; two-way ANOVA, *p* < 0.01; *n* = 3-4). (S, U, W) GFAP expression is reduced in Trem2^KO^ mice at 14 dpi (two-way ANOVA, *p* < 0.01; *n* = 3-4). GFAP+ astrocytes in Trem2^KO^ mice (W, X) do not form the dense glial scar observed in WT mice (S, T; CD11b, magenta; GFAP, blue; scale bar, 100 µm). (Y, Z) Summary schematic created with BioRender.com.

### TREM2 organizes lesion-associated inflammation and astroglial containment after SCI

We next asked whether TREM2 regulates the organization of the post-injury myeloid response. After SCI, monocyte-derived macrophages (MDMs) accumulate within the lesion core during the first 1-2 weeks and become progressively confined to the injury epicenter by the developing fibro-gliotic scar (Kigerl et al., 2006; Thawer et al., 2013; Zhu et al., 2015). This stereotypic response was disrupted in *Trem2*^KO^ mice. Iba1 immunolabeling revealed reduced accumulation of myeloid cells at the lesion epicenter at 7 and 14 dpi (Fig. 1F), and flow cytometry confirmed a reduction in epicenter microglia (CD11b^+^/CD45^low^) at 7 dpi (Fig. 1N-P; Supplemental Fig. 1). By 42 dpi, CD11b labeling showed fewer lesion-center macrophages in *Trem2*^KO^ mice together with increased macrophage accumulation at the lesion border, indicating an altered spatial organization of the chronic inflammatory response (Fig. 1H-M).In contrast, *Trem2* deletion did not reduce accumulation of CD11b^+^/CD45^hi^ MDMs (Supplemental Fig. 2A), arguing against impaired monocyte recruitment as the primary defect. Consistent with this interpretation, scRNA-seq analyses revealed low Trem2 expression in monocytes but enrichment in lesion-associated microglia and MDM populations (Supplemental Fig. 2B) (Brennan et al., 2022). Together, these findings suggest that TREM2 is not required for monocyte entry into the injured spinal cord but instead regulates the organization and phenotypic maturation of lesion-associated myeloid cells after SCI.

One predicted consequence of disrupted TREM2-dependent myeloid responses is failure of lesion containment (Kigerl et al., 2007; Bellver-Landete et al., 2019; Zhou et al., 2020; Brennan et al., 2022). Consistent with this model, CNS macrophages in WT mice remained confined to the lesion core, whereas macrophages in *Trem2*^KO^ mice breached the astroglial border and dispersed throughout surrounding white matter (Fig. 1H-M). This altered organization of the inflammatory response was accompanied by pronounced tissue pathology. *Trem2*^KO^ lesions contained large cavities that extended beyond the astroglial border into adjacenet white matter (Fig. 1Q, V-X), while the dense GFAP+ astroglial border characteristic of WT mice was replaced by a less organized astrocyte response (Fig. 1Q-X). A more detailed assessment of lesion architecture, using H&E staining and GFAP immunolabeling, revealed that in *Trem2*^KO^ mice, large cavities extended beyond the astroglial border into white matter, a pathological feature that clearly distinguished from those in SCI WT mice (Fig. 1Q, V-X). Hypertrophic GFAP+ astrocytes formed a prominent cuff around the lesion core in WT mice (Fig. 1Q, R-T), whereas this astroglial border was less organized in *Trem2*^KO^ mice (Fig. 1V-X). Astrocytes in *Trem2*^KO^ mice frequently oriented perpendicular to the meninges and localized near regions of cavitation (compare Fig. 1T&X). Together, these findings indicate that TREM2-dependent myeloid responses are required for effective lesion containment and coordinated astroglial remoedling after SCI.

### *Trem2* deficiency worsens lesion pathology and impairs locomotor recovery after SCI

Because *Trem2* deficiency impaired lesion-associated myeloid responses and disrupted astroglial corralling at the injury epicenter, these changes were predicted to worsen lesion pathology and limit functional recovery. We therefore evaluated whole-lesion histopathology and open-field locomotor function after SCI. Beginning at 14 dpi and persisting through 42 dpi, *Trem2*^KO^ mice showed significantly impaired locomotor recovery relative to SCI WT mice (Fig. 2A). By 42 dpi, *Trem2*^KO^ mice failed to recover consistent coordinated locomotion; 100% of WT mice (n=8/8) recovered some coordination compared with 33% of *Trem2*^KO^ mice (n=2/6) (Fig. 2B; chi-square; p<0.01). BMS subscores, which measure refined indices of locomotion such as paw position during stepping, were also significantly reduced in SCI *Trem2*^KO^ mice (Fig. 2C; p<0.01 vs. WT). Impaired locomotor recovery in SCI *Trem2*^KO^ mice was accompanied by larger lesions and significantly less spared white matter (Fig. 2D-J). At 42 dpi, BMS scores and subscores were significantly correlated with both lesion volume and spared white matter (Fig. 2K-L; linear regression analysis, p<0.01), with individual mice clustering largely by genotype. Together with the disrupted myeloid and astroglial organization shown in Fig. 1, these data indicate that *Trem2* deficiency exacerbates lesion pathology and impairs spontaneous locomotor recovery after SCI.

**Figure 2.**
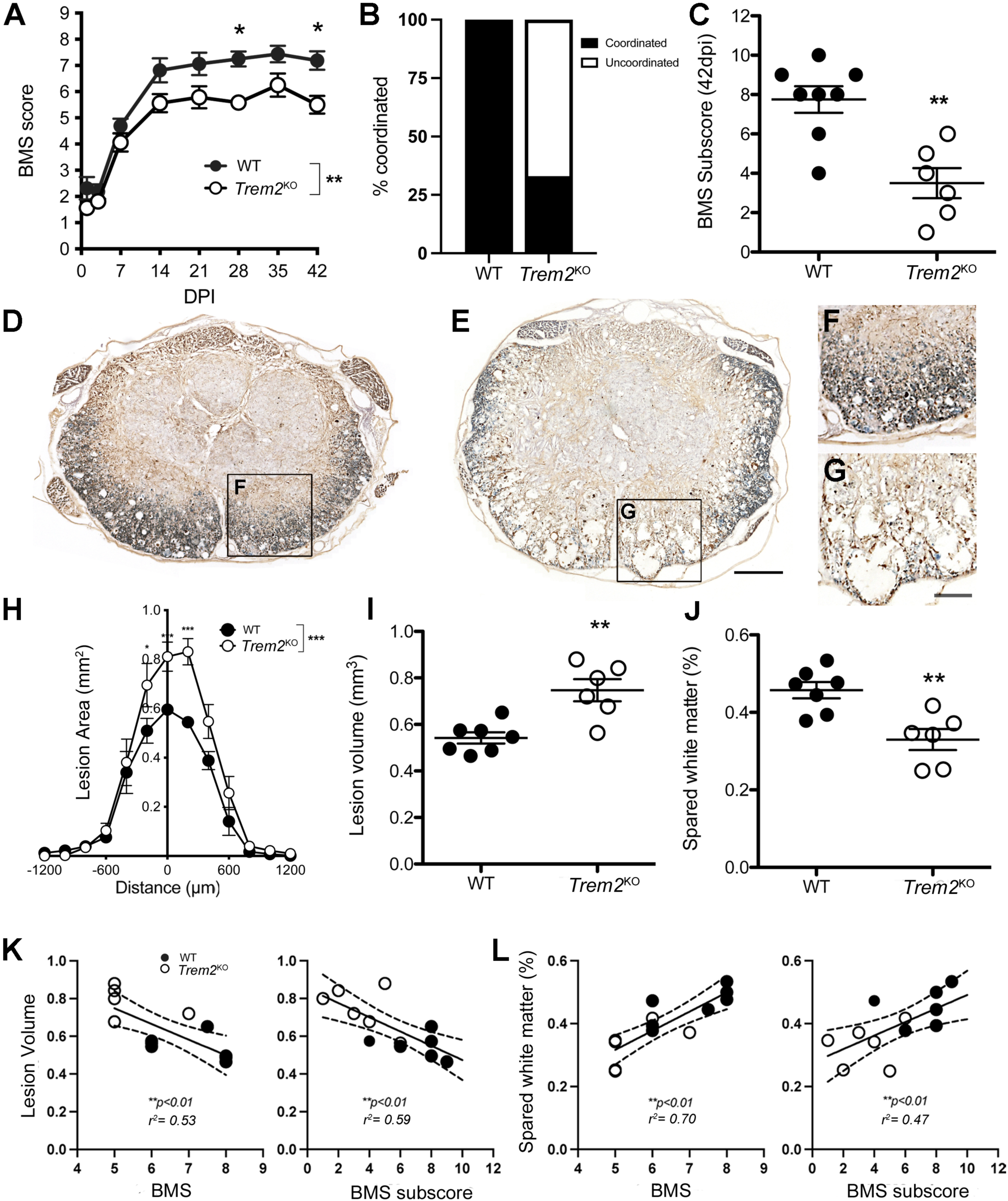
TREM2 deficiency impairs locomotor recovery and exacerbates lesion pathology. (A) Basso Mouse Scale (BMS) scores were reduced in *Trem2*^KO^ mice compared to wild-type (WT) mice through 42 days post-injury (dpi) (*2-way ANOVA mixed-effects analysis; p<0.01*; n=6-8). (B) *Trem2*^KO^ mice exhibited impaired recovery of forelimb-hindlimb coordination (*chi-square p<0.01; Fisher’s exact test p<0.05*). (C) BMS subscores at 42 dpi were reduced in *Trem2*^KO^ mice (*t-test; p<0.01*). Histological analyses revealed larger lesion volumes in *Trem2*^KO^ compared with WT mice (E, G, H, I, J; *2-way ANOVA; p<0.001;* n=6-8), and reduced spared white matter (D, F, H, I, J; *t-test; p<0.01*; n=6-8). BMS scores and subscores at 42 dpi were significantly correlated with lesion volume and percentage of spared white matter at the injury epicenter (K-L; *linear regression; p<0.01*; n=6-8). Animals clustered by genotype in the regression analyses, with open circles representing *Trem2*^KO^ mice and filled circles representing WT mice. Scale bars: D-E, 200 µm; F-G, 100 µm.

Global *Trem2* deficiency worsened lesion pathology and impaired locomotor recovery after SCI, but both microglia and infiltrating MDMs express TREM2. To determine which myeloid population mediates this protection, radiation bone marrow chimeras were generated to selectively express TREM2 in either microglia or MDMs. WT mice receiving WT bone marrow (WT-WT) and *Trem2*^KO^ mice receiving *Trem2*^KO^ bone marrow (KO-KO) served as controls for irradiation and bone marrow engraftment. WT mice receiving *Trem2*^KO^ bone marrow (KO-WT) and *Trem2*^KO^ mice receiving WT bone marrow (WT-KO) were used to assess the relative contributions of TREM2-expressing microglia and MDMs, respectively. All mice received moderate mid-thoracic (T9) spinal contusion injuries, and locomotor recovery was assessed through 28 dpi. Consistent with the phenotype observed in Fig. 2, KO-KO mice showed impaired recovery of locomotor function relative to WT-WT mice (Fig. 3A,B), including reduced coordination at 28 dpi (coordination subscore: 1.8 WT vs. 0.875 KO; t-test, *p<0.05*; 67% of WT-WT mice [n=4/6] were mostly coordinated compared with 28% of KO-KO mice [n=2/8]). Notably, selective expression of TREM2 in either microglia (KO-WT) or MDMs (WT-KO) improved locomotor recovery to levels comparable to WT-WT mice (WT-WT vs. KO-WT, *p>0.05*; WT-WT vs. WT-KO, *p>0.05*; Fig. 3B).

**Figure 3.**
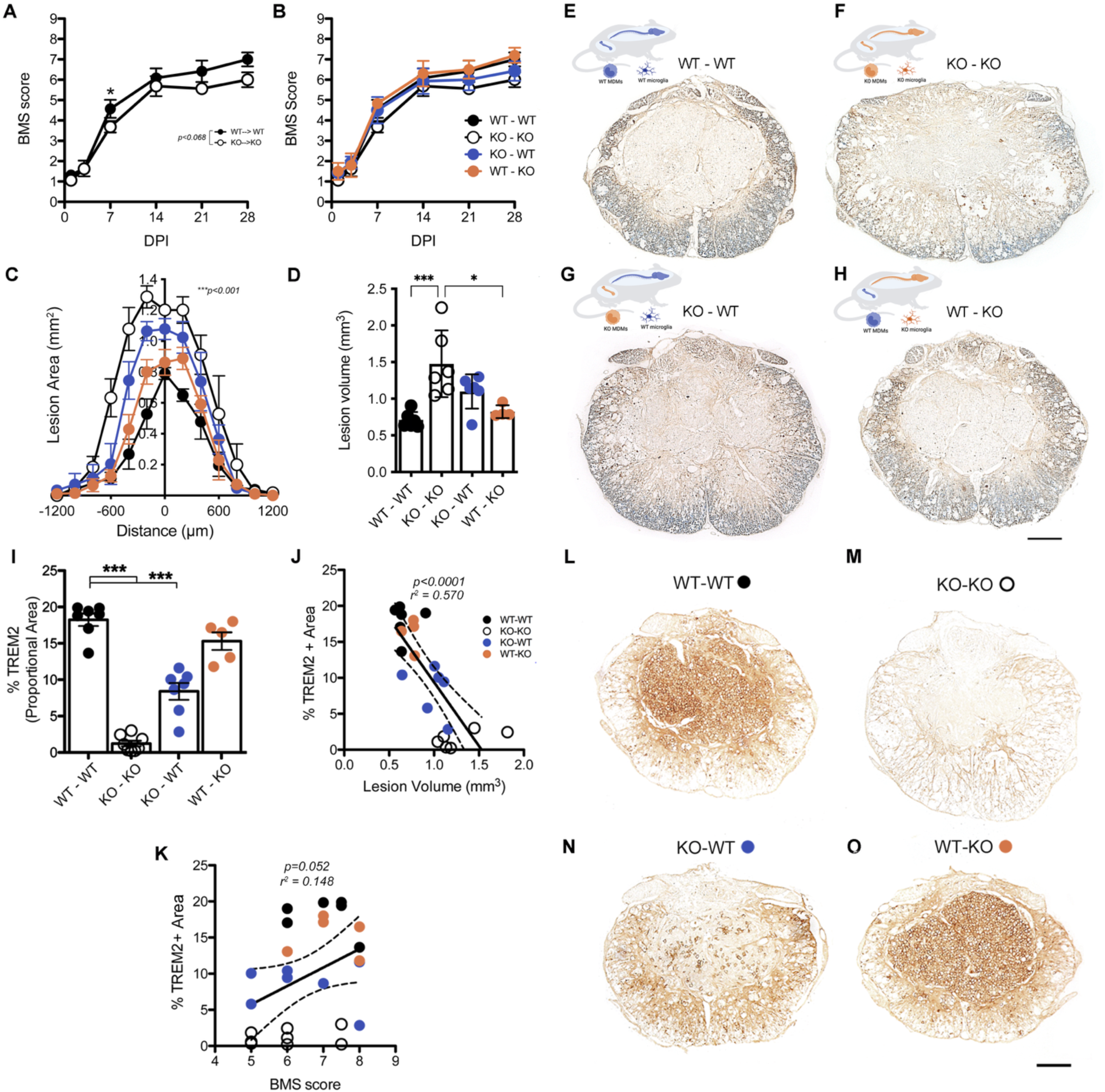
Restoring TREM2 expression in MDMs or microglia improves recovery after spinal cord injury (SCI). Using bone marrow chimeras, TREM2 expression was selectively restored to monocyte-derived macrophages (MDMs; WT-KO) or microglia (KO-WT). (A-B) Basso Mouse Scale (BMS) scores were reduced in KO-KO mice after SCI, compared with WT-WT mice, confirming the phenotype observed in Fig. 2 (mixed effects *2-way ANOVA; p=0.068;* *Šídák’s multiple comparisons test p<0.05; n=5-8). Restoration of TREM2 expression in either MDMs (WT-KO) or microglia (KO-WT) improved locomotor recovery, with greater recovery observed in WT-KO mice (B). (C-H) Lesion volume was increased in KO-KO mice (D, F) compared with WT-WT controls (D, E), confirming the pathological phenotype observed previously (Fig. 2; 2*-way ANOVA p<0.001*; n=5-8). Restoration of TREM2 expression in MDMs (H; WT-KO) normalized lesion pathology to levels comparable to WT-WT mice (D), whereas restoration of TREM2 expression in microglia (G; KO-WT) significantly reduced pathology, but lesion volumes remained greater than those in WT-WT mice (D). Representative EC/NF labeling from each experimental group is shown in E-H (scale bar, 200 µm). (I) Restoration of TREM2 in MDMs (O; WT-KO) restored overall TREM2 expression at the injury epicenter to levels comparable to WT-WT mice (L). TREM2 expression in microglia alone (N; KO-WT) increased overall TREM2 levels relative to KO-KO mice (M) but remained lower than WT-WT mice (*ANOVA p<0.001*; n=5-8). (J-K) TREM2 expression at the injury epicenter was inversely correlated with lesion volume (J, linear regression, p<0.001) and positively correlated with BMS score (K, linear regression, p=0.052). Thus, higher TREM2 expression was associated with reduced tissue pathology and improved locomotor recovery. Representative TREM2 labeling (L-O) confirms successful restoration of TREM2 expression in specific myeloid cell populations. Schematics created with Biorender.com.

Lesion volume analysis revealed significantly smaller lesions in WT-WT mice than in KO-KO mice (Fig. 3C-F), with intermediate lesion volumes in mice expressing TREM2 in microglia (KO-WT; Fig. 3C,D,G) or MDMs (WT-KO; Fig. 3C,D,H). Lesion volumes in mice expressing TREM2 only in microglia (KO-WT mice), remained significantly larger than those in WT-WT mice, whereas restoration of TREM2 expression in MDMs (WT-KO) reduced lesion pathology to levels comparable to WT-WT controls (Fig. 3D). These data suggest that TREM2 expression in MDMs is particularly effective in limiting lesion expansion, whereas microglial TREM2 is sufficient to improve functional recovery but may provide less complete protection against lesion pathology.

TREM2 immunolabeling confirmed selective restoration of TREM2 expression in the bone marrow chimera model. As expected, overall TREM2 labeling was greatest in WT-WT mice, and minimal or absent in KO-KO mice (Fig. 3I,L,O). Restricting TREM2 expression to microglia (KO-WT; Fig. 3N) increased lesion TREM2 labeling relative to KO-KO mice, but remained significantly lower than WT-WT levels (Fig. 3I, *p* < 0.0001; compare Figs. 3L-N). In contrast, selective TREM2 expression in MDMs (WT-KO; Fig. 3O) restored lesion TREM2 expression to levels comparable to WT-WT mice (Fig. 3I, compare Figs 3L,O). Across chimeric mice, higher TREM2 expression at the injury was associated with smaller lesion volumes and improved locomotor recovery (Fig. 3J,K). Together, these data indicate that outcome from SCI is better when either microglia or MDMs express TREM2; however, MDM-associated TREM2 expression provid particularly strong protection against lesion expansion.

### TREM2 deficiency suppresses injury-induced myeloid transcriptional programs after SCI

Because restoration of TREM2 expression improved recovery and reduced lesion pathology in bone marrow chimeras, bulk RNA-seq was used to determine whether *Trem2* deficiency alters injury-associated transcriptional programs at the lesion epicenter. Lesion-centered spinal cord tissue was collected from sham and SCI WT and *Trem*2^KO^ mice at 7 dpi, a time when intraspinal myeloid cells dominate the lesion site. Differentially expressed genes (DEGs) were defined by ≥ 2-fold change in expression and an FDR-adjusted p-value <0.05.

No DEGs were detected between Sham WT and sham *Trem*2^KO^ spinal cords, indicating that *Trem2* loss does not produce major baseline transcriptional changes detectable by bulk-tissue RNA-seq. In contrast, SCI WT and *Trem*2^KO^ spinal cords differed by 58 DEGs at 7 dpi (Fig. 4A-C). Only two genes were increased in SCI *Trem*2^KO^ lesions, whereas 56 were decreased. *Trem2* was the most strongly downregulated transcript, confirming *Trem*2^KO^ genotype and the robust injury-associated induction of *Trem2* in SCI WT spinal cord.

**Figure 4.**
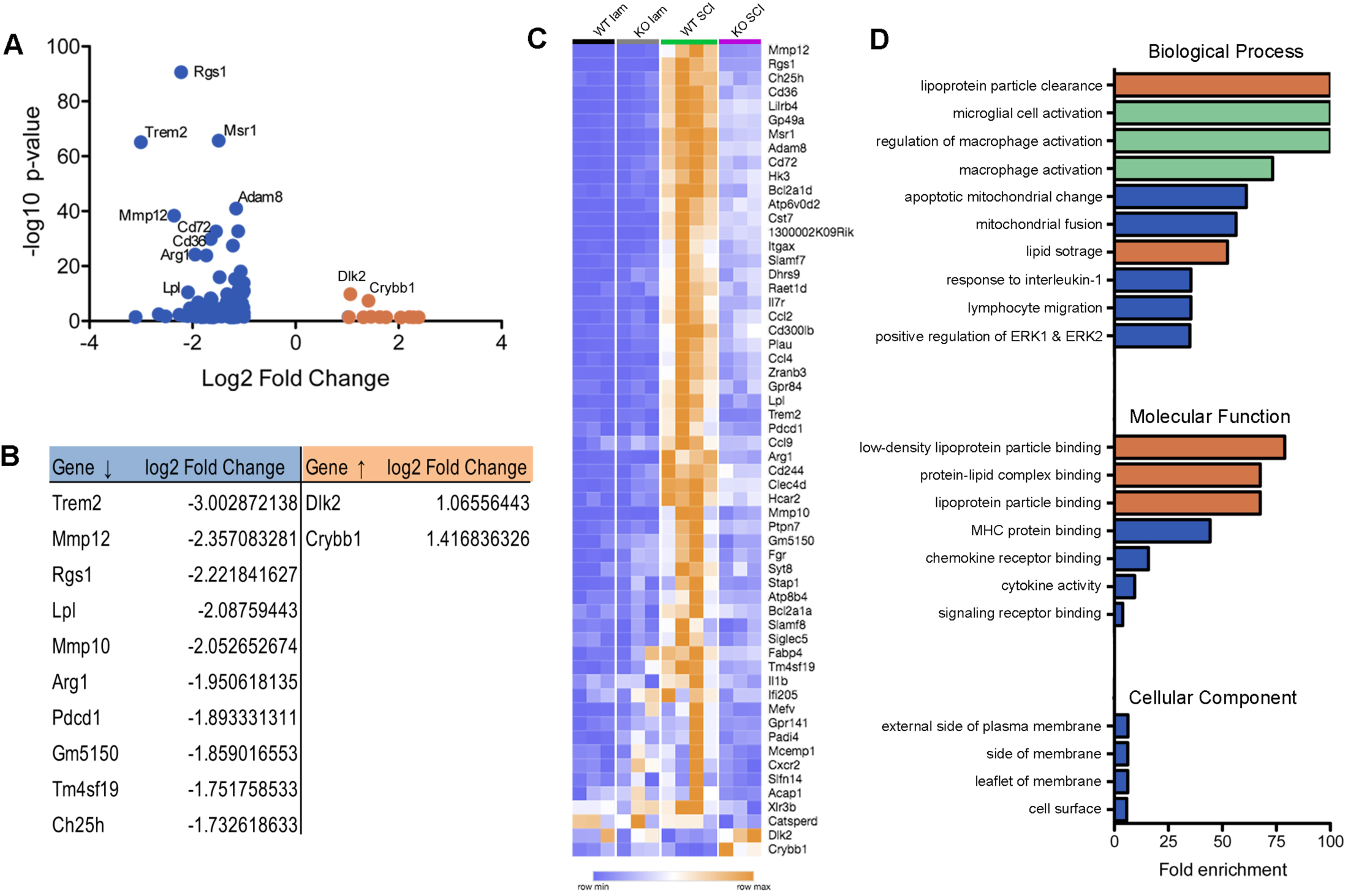
TREM2 deficiency impairs macrophage and microglial gene expression programs after SCI. RNA-seq analysis at 7 days post-injury revealed that TREM2 deficiency predominantly reduced expression of genes associated with inflammation and macrophage activation at the epi-center (A-D). (A) Volcano plot showing differentially expressed genes (DEGs) between WT and *Trem*2^KO^ SCI mice (≥ 2-fold change; FDR-adjusted *p* < 0.05). (B) Top 10 genes decreased in *Trem*2^KO^ mice relative to WT controls. *Trem2* was the most significantly downregulated transcript, confirming the knockout. Only two genes were significantly increased in *Trem*2^KO^ mice. (C) Heatmap showing expression of DEGs across WT laminectomy, *Trem*2^KO^ laminectomy, WT SCI, and *Trem*2^KO^ SCI groups. (D) Overrepresentation analysis of DEGs identified multiple enriched Gene Ontology (GO) terms (FDR-adjusted *p* < 0.05). Enriched biological process categories were predominantly associated with macrophage and microglial activation (green) and lipid metabolism (orange). Enriched molecular function categories were primarily related to lipid binding (orange) and cytokine/chemokine signaling (blue). Enriched cellular component categories were largely associated with membrane-related processes, consistent with altered phagocytic and immune functions in *Trem*2^KO^ mice.

Panther GO-slim overrepresentation analysis of the 58 DEGs identified enriched categories associated with microglia and macrophage activation, lipid clearance, lipid binding and storage, lymphocyte migration, cytokine and chemokine signaling, and ERK1/2 regulation (Fig. 4D). Because nearly all DEGs were downregulated in *Trem*2^KO^ lesions, these findings indicate that TREM2 signaling is required for an injury-induced myeloid transcriptional program enriched for activation, lipid handling, and inflammatory signaling pathways.

Because pathway analysis implicated myeloid activation and lipid metabolism, Disease-Associated Microglia (DAM)-associated genes were evaluated as a biologically relevant injury-response signature. DAM states emerge in response to CNS injury and neurodegeneration and are characterized by coordinated induction of genes involved in phagocytosis, lipid metabolism, lysosomal activity, debris clearance, and inflammatory remodeling (Keren-Shaul et al., 2017; Deczkowska et al., 2018). Consistent with the pathway-level analysis, hierarchical clustering revealed reduced expression of canonical DAM-associated genes, including *Apoe*, *Lpl*, *Tyrobp*, *Cst7*, *Itgax*, and *Clec7a,* in *Trem*2^KO^ tissue relative to SCI WT controls (Supplemental Fig. 3). Given the established role of TREM2 I promoting DAM transitions, these findings indicate that TREM2 supports a DAM-like injury response program at the lesion epicenter rather than simply serving as a marker of activated microglia or macrophages.

To identify transcriptional regulators that may organize this TREM2-dependent lesion signature, ChEA3 transcription factor enrichment analysis was performed using the 58 DEGs. SPI1, which encodes PU.1, emerged as the top-ranked transcription factor and was the only candidate identified across all six ChEA3 reference libraries (Supplemental Fig. 4). This result is consistent with the established role of Pul1 in myeloid cell differentiation, survival, proliferation, and phagocytosis (Cakir et al., 2022; Zhao et al., 2022) and further supports a myeloid origin for the bulk RNA-seq signature.

Other highly ranked regulators included CEBPE, a SPI1-associated transcription factor involved in myeloid differentiation, and TFEC, a macrophage- and microglia-enriched MiT family transcription factor regulated by SPI1/PU.1 (Tavor et al., 2002; Bedi et al., 2009). Because MiT family members regulate lysosomal programs and influence lipid uptake and transport, enrichment of TFEC further links TREM2 signaling to myeloid cell activation and lipid processing pathways (Sardiello et al., 2009; Lewcock et al., 2020). Together, these data identify a PU.1-centered regulatory network as a candidate upstream mechanism controlling the TREM2-dependent myeloid gene programs reduced in *Trem*2^KO^ spinal cord after injury. Additional highly ranked candidates included MTF1 and NFE4, transcription factors implicated in neuroinflammatory responses after ischemic injury (Bui et al., 2026). Together, these analyses nominate a PU.1-centered regulatory network as a candidate upstream mechanism controlling TREM2-dependent myeloid programs after SCI.

### Single-cell RNA sequencing localizes *Trem2* expression to lipid-processing microglia and MDM subsets after SCI

Bulk RNA-seq identified a TREM2-dependent lesion signature enriched for myeloid activation, phagocytosis, lipid handling, and lysosomal pathways. To identify the myeloid cell populations most likely to contribute to this lesion-level signature, previously generated scRNA-seq datasets from injured and control spinal cords were interrogated (Brennan et al., 2022). Because both microglia and MDMs populate the injury site and can adopt lipid-processing phenotypes, analyses focused on these two myeloid cell subsets.

*Trem2* expression was detected in 62.7% of microglia and 65.7% of MDMs after SCI, identifying both populations as likely contributors to the TREM2-associated lesion signature (Fig. 5A-C). Computational isolation of the microglia cluster identified 11 transcriptionally distinct microglia subsets previously defined by Brennan *et al*. (2022) (Fig. 5D). *Trem2* expression was highest in the “Lipid processing 2” microglia subset, which was enriched for genes associated with lysosomal activity and lipid handling, including *Ctsd, Ctsz, Apoe, Gm, and Trem2*. In contrast, *Trem2* expression was lowest in the “Homeostatic 1” microglia subset, which expressed canonical homeostatic markers including *P2ry12, ler5, Adbr1, Txnip, and IL6ra*.

**Figure 5.**
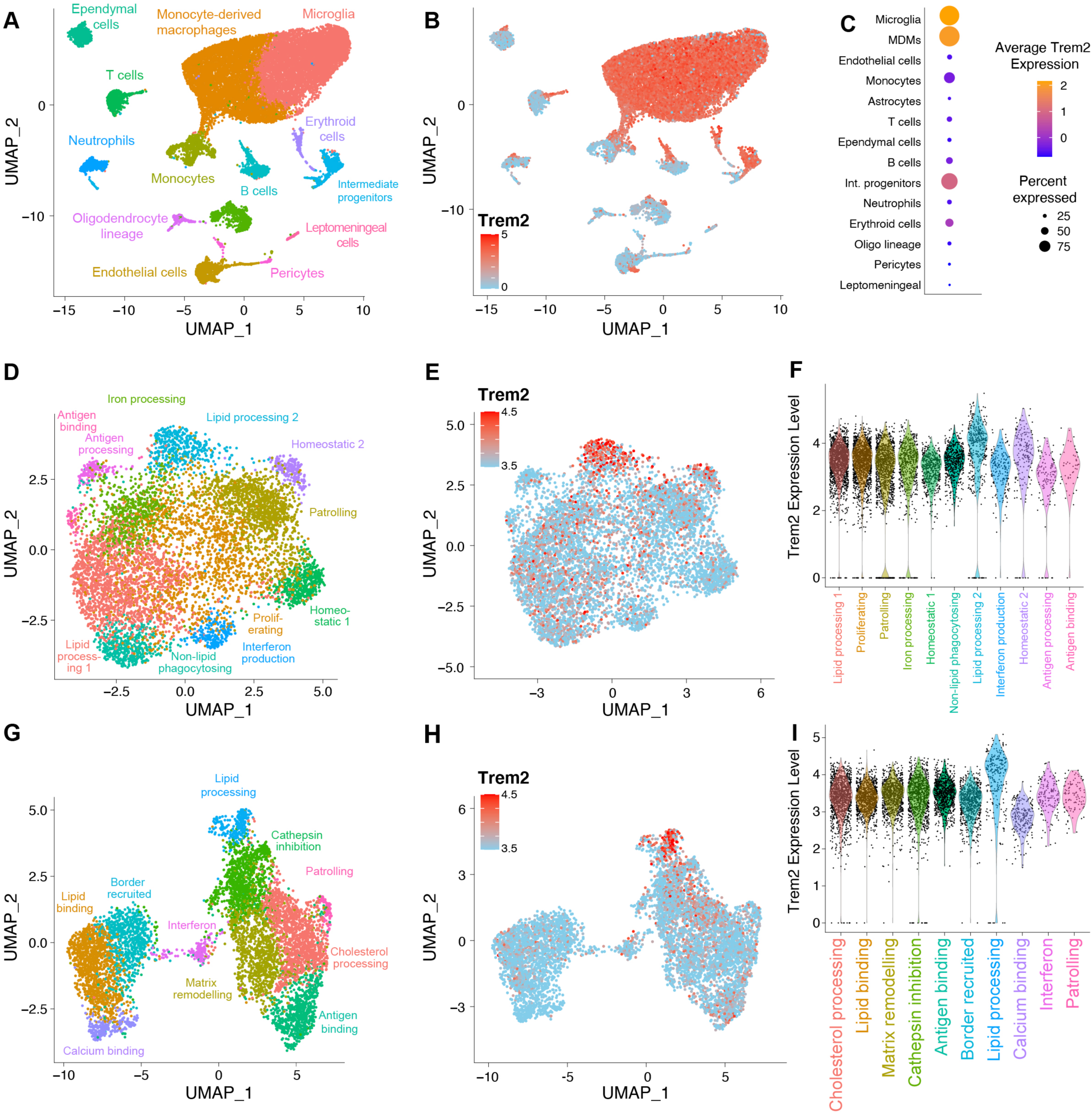
scRNA-seq identifies lipid-processing microglia and macrophages as the principal Trem2-expressing myeloid populations after SCI. Single-cell RNA sequencing (scRNA-seq) was performed on spinal cord tissue from wild-type C57BL/6 mice at 7 days post-injury (dpi) (Brennan et al, 2022). (A-C) *Trem2* expression after SCI is highest in microglia and monocyte-derived macrophages (MDMs), with lower expression detected in intermediate progenitor populations. (D-F) *Trem2* is broadly expressed across microglial subsets but is enriched in Lipid Processing 2 microglia. (G-I) Trem2 is similarly expressed across multiple MDM subsets, with highest expression observed in lipid-processing MDMs.

A parallel analysis of MDMs revealed 10 transcriptionally distinct subsets (Fig. 5G-I). *Trem2* expression was highest in the “Lipid processing” MDM subset, characterized by elevated expression of genes associated with lipid metabolism and lysosomal activity, including *Ctsd, Apoe, and Cd63*. *Trem2* expression was lowest in the “Calcium binding” subset, which expressed *S100e4, S100e6*, and *S100e10* (Fig. 5I). Thus, in both major lesion-associated myeloid cell populations, *Trem2* expression was enriched within lipid-processing subsets rather than being uniformly distributed across all cell states.

Together, these analyses identify lipid-processing microglia and MDMs as the predominant *Trem2*-expressing myeloid populations after SCI. When considered alongside the bulk RNAseq and bone marrow chimera data, these findings suggest that lipid-processing myeloid cell subsets contribute substantially to the TREM2-dependent protective response observed after SCI.

### TREM2 promotes lipid-associated macrophage programs and lipid accumulation after SCI

Because both bulk RNA-seq and scRNA-seq implicated lipid-handling pathways, lipid-associated macrophage (LAM) signatures were examined next. LAMs were originally identified in metabolically stressed, lipid-rich tissues, where TREM2 regulates transcriptional programs involved in lipid uptake, lipid metabolism, phagocytosis, lysosomal activity, energy metabolism, and macrophage survival (Jaitin et al., 2019). This framework is particularly relevant to SCI, where lesion-associated myeloid cells must process large amounts of myelin and membrane-derived lipid debris.

Hierarchical clustering of LAM-associated genes revealed reduced expression of this signature in *Trem2*^KO^ lesions, including decreased expression of *Fabp4*, *Cd36*, *Lpl*, and *Trem2* (Fig. 6A). These findings are consistent with previous studies showing that *Trem2* deficiency impairs myelin clearance and suppresses lipid-handling genes, including *Cd36*, *Lpl*, *Apoe*, and *Msr1*, in microglia and macrophages (Gao et al., 2023; Wu et al., 2026). Together, these data indicate that TREM2 signaling supports a conserved LAM-like transcriptional program at the SCI lesion center.

**Figure 6.**
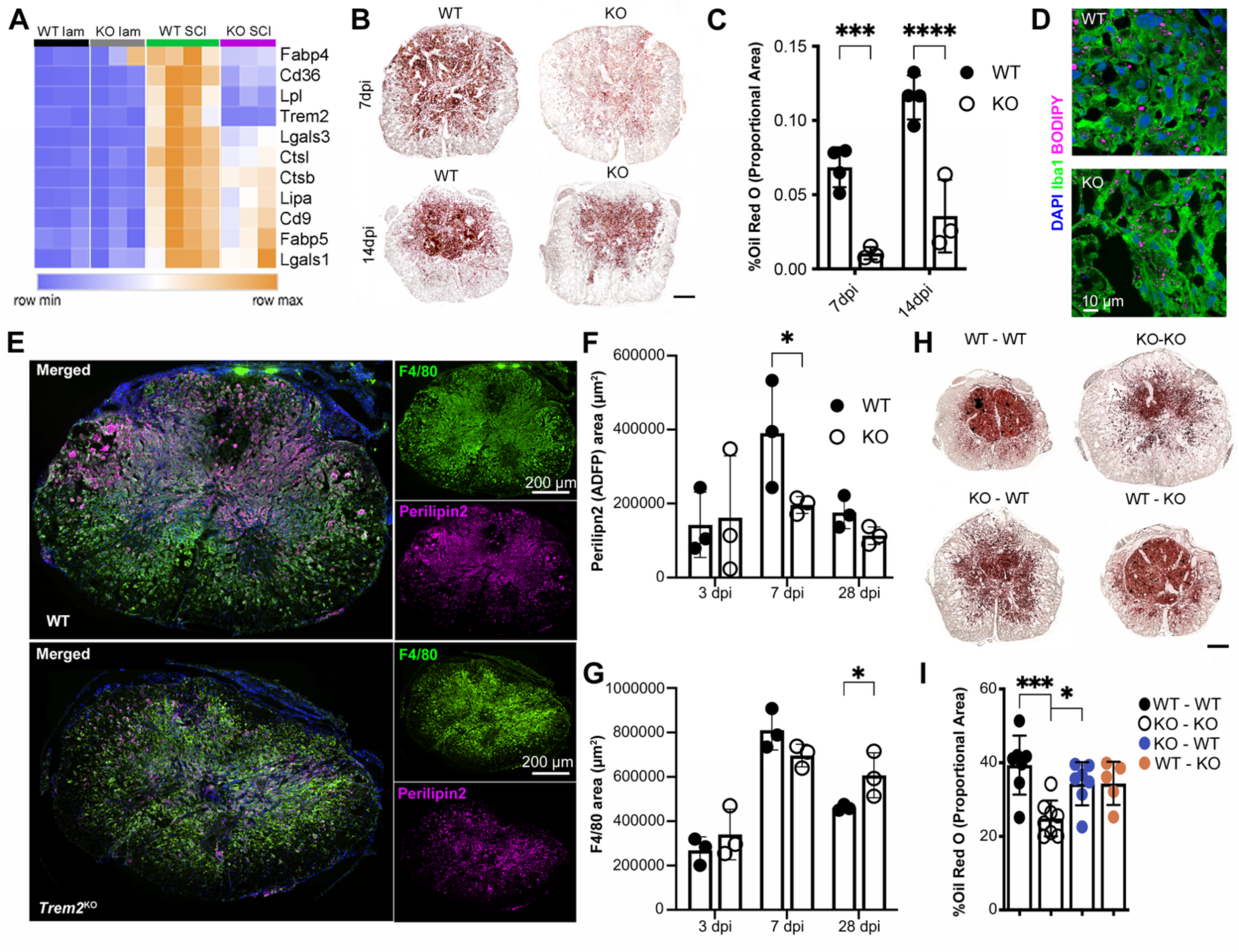
TREM2 deficiency impairs lipid-associated macrophage responses after SCI. Bulk RNA-seq identified enrichment of lipid-processing and lipid-binding pathways among TREM2-dependent gene programs (Fig. 4), and scRNA-seq demonstrated highest *Trem2* expression in lipid-processing microglia and monocyte-derived macrophages (MDMs) (Fig. 5). Therefore, expression of lipid-associated macrophage (LAM) markers was evaluated following SCI. (A) LAM-associated gene expression in WT and *Trem2^KO^* mice (Jaitin et al, 2019). Compared with WT mice, *Trem2^KO^* mice exhibited reduced LAM-associated signatures after SCI. (B, C) Oil Red O staining revealed reduced accumulation of lipid-laden macrophages in *Trem2^KO^* mice at 7 and 14 dpi (two-way ANOVA, *p* < 0.01; *n* = 3-4). (D) Representative BODIPY staining at 7 dpi (Iba1, green; BODIPY, magenta; DAPI, blue) demonstrating intracellular lipid accumulation in lesion-associated myeloid cells. (E-G) Perilipin-2 (ADFP) immunolabeling (F4/80, green; ADFP, magenta; DAPI, blue) at 3, 7, and 28 dpi confirmed intracellular lipid accumulation within lesion macrophages. *Trem2^KO^* mice exhibited significantly reduced ADFP labeling within F4/80+ cells at 7 dpi compared with WT mice (E, F; two-way ANOVA, *p* < 0.05; *n* = 3). This reduction was not attributable to differences in macrophage abundance, as F4/80 immunoreactivity did not differ significantly between genotypes (F, G; two-way ANOVA; *p* < 0.05, \*\**p* < 0.001, \*\*\**p*< 0.0001; *n* = 3). (H-I) Restoration of TREM2 expression in either MDMs (WT-KO) or microglia (KO-WT) restored lipid accumulation at the injury epicenter (ANOVA, *p* < 0.01; *n* = 5-8). See methods for epicenter selection criteria. Any differences in spinal cord cross-sectional area are likely attributed to differences in lesion compaction rather than histological section selection.

If TREM2 promotes a LAM-like adaptation after SCI, loss of *Trem2* would be predicted to impair lipid accumulation within lesion-associated macrophages. Consistent with this prediction, *Trem2*^KO^ mice exhibited significantly reduced Oil Red O staining at 7 and 14 dpi (Fig. 6B,C), indicating reduced neutral lipid accumulation within lesion-associated macrophages. BODIPY labeling confirmed intracellular localization of lipid within Iba1+ and F4/80+ myeloid cells (Fig. 6D). Similarly, immunostaining for ADFP/PLIN2, a lipid droplet-associated protein, also known as perilipin 2, revealed reduced intracellular lipid accumulation in *Trem2*^KO^ macrophages (Fig. 6E-G). In WT mice, ADFP/PLIN2 labeling peaked at 7 dpi and coincided with maximal F4/80+ macrophage accumulation within the lesion epicenter. In contrast, *Trem2*^KO^ mice showed significantly reduced ADFP/PLIN2 labeling within F4/80+ macrophages at 7 dpi (Fig. 6E-F). This reduction was not attributable to reduced macrophage abundance, as F4/80 immunoreactivity did not differ significantly between genotypes (Fig. 6F, G).

Bone marrow chimera experiments were then used to determine whether TREM2 expression in either major lesion-associated myeloid population could support this lipid-adaptive response. Consistent with the global *Trem2* knockout phenotype, SCI KO-KO chimeras showed significantly reduced ORO staining at the injury epicenter relative to WT-WT mice (Fig. 6H-I). Selective expression of *Trem2* in either microglia (KO-WT) or MDMs (WT-KO) restored lipid accumulation to levels that were not significantly different from WT-WT controls (Fig. 6H-I). Thus, TREM2 expression in either resident microglia or infiltrating MDMs is sufficient to support lesion-associated lipid accumulation by CNS macrophages after SCI. *Trem2*^KO^ mice frequently displayed larger spinal cord cross-sectional areas (not quantified) at the lesion epicenter (Fig. 6B & H), consistent with improper formation of the glial scar (Fig. 1) resulting in atypical compaction of the lesion. Therefore, ORO staining is expressed as % area of total cross-section (Fig. 6I).

Viewed together with the lesion pathology and behavioral data, these findings identify TREM2-dependent lipid handling as a candidate mechanism linking myeloid cell adaptation within the lipid-rich lesion environment to lesion containment and functional recovery after SCI.

## DISCUSSION

Although TREM2 has been studied extensively in neurodegeneration and demyelinating disease, its role after traumatic SCI is poorly understood. The present data identify TREM2 as a myeloid-dependent regulator of lesion organization and recovery rather than simply a marker of activated CNS macrophages. *Trem2* deficiency disrupted myeloid containment of the lesion, impaired astroglial organization, increased tissue pathology, reduced white matter sparing, and worsened locomotor recovery. Bone marrow chimera studies further demonstrated that TREM2 expression in either microglia or infiltrating MDMs improves outcome relative to *Trem2*-deficient mice, indicating that protective TREM2-dependent mechanisms operate across multiple myeloid populations. However, these effects were not equivalent. MDM-associated TREM2 provided greater protection against lesion expansion than microglial TREM2, suggesting both shared and cell-specific functions. Together with transcriptomic and lipid analyses, these findings identify TREM2 as a coordinator of injury-induced myeloid programs that link lipid adaptation to lesion containment and functional recovery after SCI.

SCI creates an exceptionally lipid-rich environment through myelin degeneration, membrane disruption, and cell death. Because myelin debris inhibits axon growth and oligodendrocyte maturation, lesion-associated microglia and macrophages must efficiently process large quantities of lipid material to support repair (Schnell and Schwab, 1990; McKerracher et al., 1994; Mukhopadhyay et al., 1994; Robinson and Miller, 1999; Kotter et al., 2006; Kroner et al., 2014). The present data suggest that TREM2 does more than promote phagocytosis. Instead, TREM2 appears to enable a broader metabolic adaptation that allows myeloid cells to function within this lipid-rich environment. This interpretation is supported by reduced expression of LAM-associated genes, diminished lipid-droplet accumulation, and impaired functional recovery in *Trem2*-deficient mice. Similar TREM2-dependent lipid adaptation programs have been described in neurodegeneration, demyelination, obesity, and metabolic disease, suggesting that SCI engages a conserved biological response to excess lipid burden (Jaitin et al., 2019; Nugent et al., 2020; Gouna et al., 2021).

Transcriptomic analyses further suggest that these responses are regulated through coordinated transcriptional programs rather than isolated changes in individual effector genes. Enrichment of SPI1/PU.1, CEBPE, and TFEC implicates regulatory networks linked to myeloid cell differentiation, phagocytosis, lysosomal adaptation, and lipid metabolism after SCI. Because ChEA3 analysis is inferential, these data do not establish direct regulatory control. Future studies incorporating cell-type-specific perturbation, chromatin profiling, and spatial transcriptomics will be needed to determine whether these transcription factors actively drive TREM2-dependent repair programs in lesion-associated microglia and MDMs.

An important implication of these findings is that lipid accumulation in lesion macrophages may reflect successful adaptation, rather than pathology. Lipid-laden macrophages are often viewed as pathological because they resemble foam cells found in atherosclerotic lesions (Guo et al., 2016; Zhu et al., 2017). However, *Trem2* deficiency reduced lipid-droplet accumulation while simultaneously worsening lesion pathology and functional recovery. These findings suggest that lipid droplet formation serves a protective role by sequestering and processing excess lipid generated by SCI. Under this model, TREM2-dependent lipid storage is not simply a consequence of debris uptake but a mechanism that supports macrophage function in the injured spinal cord. Failure to establish this metabolic state could impair debris processing, alter inflammatory signaling, and compromise tissue repair.

The data also suggest that TREM2 influences lesion architecture. *Trem2*-deficient mice exhibited disrupted macrophage corralling, impaired astroglial organization, increased cavitation, and larger lesions. Similar pathological features occur when microglia-dependent repair programs are disrupted after SCI (Bellver-Landete et al., 2019; Brennan et al., 2022). Notably, loss of microglia CCL2 signaling impairs astroglial scar formation and worsens recovery after SCI (Brennan et al., 2022), Reduced *Ccl2* expression in *Trem2*^KO^ lesions (Fig. 4C) suggests that TREM2 regulates chemokine networks involved in myeloid-astrocyte communication. Although the present data do not establish causality, they raise the possibility that TREM2-dependent lipid adaptation and chemokine signaling cooperate to stabilize the lesion border and promote astroglial scar formation.

The chimera experiments indicate that microglia and MDMs perform overlapping but nonidentical TREM2-dependent functions. Selective expression of TREM2 in either population improved functional recovery and restored lesion-associated lipid accumulation relative to *Trem2*-deficient mice, indicating that both cell types can engage protective lipid-adaptive programs. However, protection against lesion expansion was greatest when TREM2 signaling was restored in MDMs, suggesting that infiltrating macrophages play a particularly important role in managing the substantial lipid burden that accumulates within the lesion core. These findings support a model in which TREM2 regulates shared lipid-adaptive responses across CNS macrophage populations while also enabling cell-specific contributions to tissue repair.

Recent SCI studies have reported both protective and detrimental effects of TREM2 signaling (Gao et al., 2023; Zhao et al., 2025; Wu et al., 2026). Differences in injury severity, timing, genetic background, microbiome composition, and the relative contributions of microglia versus infiltrating macrophages likely contribute to these divergent findings (Brekke et al., 2018; Ericsson and Franklin, 2021; Long et al., 2021; Yoshiki et al., 2022). The present data support a context-dependent role for TREM2 after SCI, with distinct contributions from microglia and infiltrating MDMs.

TREM2 may also influence recovery through mechanisms outside the injured spinal cord. TREM2-dependent macrophage populations regulate systemic lipid metabolism and inflammatory homeostasis, raising the possibility that peripheral TREM2 signaling contributes to the metabolic dysfunction and chronic inflammation that develop after SCI (Sauerbeck et al., 2015; Gater Jr et al., 2019; Jaitin et al., 2019; Gater Jr et al., 2021; Goodus et al., 2021; Dolbow et al., 2022; Shin et al., 2022). Although lesion-localized TREM2 induction, lipid-associated macrophage responses, and chimera rescue experiments support an important role for TREM2 within the injured spinal cord, the use of global *Trem2* knockout mice prevents definitive separation of lesion-intrinsic and systemic effects. Conditional and temporally controlled *Trem2* manipulations are needed to determine how CNS and peripheral TREM2-dependent pathways interact to influence recovery after SCI.

Several limitations of the current study warrant consideration. First, the bulk RNAseq dataset was generated from heterogeneous lesion-centered spinal cord segments; consequently, genotype-associated DEGs may reflect differences in cell abundance, lesion composition, transcriptional state, or combinations of these factors. Second, the scRNA-seq analyses relied on a previously published WT C57BL/6 SCI dataset and therefore localize *Trem2*-expressing cell populations rather than define cell-intrinsic effects of *Trem2* deletion. Third, GO overrepresentation analysis based on thresholded DEGs and may miss coordinated pathway-level changes occurring below individual-gene significance thresholds. Fourth, although ORO, BODIPY, and ADFP/PLIN2 analyses support altered lipid accumulation in intraspinal *Trem2^KO^* macrophages, lipid species, cholesterol metabolism, lysosomal processing, and lipidomic composition were not directly measured. Finally, the mechanistic relationship between TREM2-dependent lipid handling and astroglial scar organization remains unresolved.

In summary, these data identify TREM2 as a regulator of lipid-adaptive myeloid responses after SCI. TREM2 promotes lesion containment, tissue preservation, and locomotor recovery while supporting transcriptional and metabolic programs associated with lipid handling. Rather than functioning solely as a receptor for debris recognition, TREM2 appears to enable CNS macrophages to adapt to the profound lipid burden created by SCI. These findings expand current understanding of TREM2 biology and suggest that strategies designed to enhance TREM2 signaling may have therapeutic potential across acute CNS injuries, including SCI, traumatic brain injury and stroke.

## Data availability

Gene expression data for single-cell RNA sequencing experiments are available on Gene Expression Omnibus (GEO) (GSE196928). Metadata for mice in sequencing studies are also available on the Open Data Commons for Spinal Cord Injury (ODC-SCI) (DOI:10.34945/F5B012). The R code used for scRNA-seq data analysis is available on GitHub at https://github.com/OSU-BMBL/Spinal-cord-scRNA-seq with the DOI code on Zenodo: 10.5281/zenodo.659055210.5281. Gene expression data for bulk RNA sequencing will be made publicly available on GEO, and the raw data and metadata associated with the paper will be made publicly available on the ODC-SCI upon publication of the paper.

## Acknowledgments

The authors thank Zhen Guan, Ajay Kumar Medipally, Yue Liu, Wenmin Lai, and Lori Hudson (Department of Neuroscience, The Ohio State University College of Medicine, Columbus, OH, USA) for their technical expertise, and Drs. Zhigang He and Yi Li (F.M. Kirby Neurobiology Center, Boston Children’s Hospital, Department of Neurology, Harvard Medical School, Boston, MA, USA) for facilitating bulk RNA-seq analysis. We also thank Dr. Marco Colonna (Washington University, St. Louis, MO, USA) for providing Trem2^KO^ mice. Funding for this work was provided by R0100019444 and R35NS111582 grants from NINDS, Wings for Life Spinal Cord Research Foundation (WFL-US-17/26), L’Oréal USA For Women in Science (FWIS) program, AAUW American Fellowship, and the Ray W. Poppleton Family endowment (PGP).

## ABBREVIATIONS

ADFP/ADRP: adipose differentiation-related protein, aka Perilipin2
APOE: apolipoprotein E
BDNF: brain-derived neurotrophic factor
BMS: Basso Mouse Scale
BODIPY: boron-dipyrromethene fluorescent dye
CCA: canonical correlation analysis
CD11b, CD36, CD45, CD68: cluster of differentiation markers
cDNA: complementary DNA
CNS: central nervous system
CR3: complement receptor 3
CREB: cAMP response element-binding protein
DAB: diaminobenzidine
DAG: diacylglycerol
DAM: Disease-Associated Microglia
DAP12/TYROBP: DNAX activation protein of 12 kDa
DEG: differentially expressed gene
DEPC: diethylpyrocarbonate
dH₂O: distilled water
DMSO: dimethyl sulfoxide
DNA: deoxyribonucleic acid
DOI: digital object identifier
dpi: days post-injury
EC: eriochrome cyanine
ERK1/2: extracellular signal-regulated kinase 1/2
EtOH: ethanol
FDR: false discovery rate
FPKM: fragments per kilobase per million mapped reads
FSC-A/FSC-H/FSC-W: forward scatter area/height/width, flow cytometry parameters
GEMs: gel beads in emulsion
GEO: Gene Expression Omnibus
GFAP: glial fibrillary acidic protein
GO: gene ontology
GRCm38: Genome Reference Consortium Mouse Build 38
H&E: hematoxylin and eosin
HBSS: Hanks’ Balanced Salt Solution
Iba1: ionized calcium-binding adapter molecule 1
i.p.: intraperitoneal
IP3: inositol trisphosphate
IRIS-EDA: Integrated RNA-seq data analyst and Interpretation System
JNK: c-Jun N-terminal kinase
KO: knockout
LAM: lipid-associated macrophage
Log2FC: log2 fold change
LogFC: log fold change
Ly6G: lymphocyte antigen 6 complex locus G
MAG: myelin-associated glycoprotein
MCP-1: monocyte chemoattractant protein-1
MDM: monocyte-derived macrophage
mm10: mouse genome assembly
NFκB: nuclear factor kappa B
NgR1: Nogo receptor 1
Nogo-A: neurite outgrowth inhibitor A
OCT: optimal cutting temperature compound
ODC-SCI: Open Data Commons for Spinal Cord Injury
OMgp: oligodendrocyte-myelin glycoprotein
OPC: oligodendrocyte progenitor cell
ORO: Oil Red O
p38: p38 mitogen-activated protein kinase
p75NTR: p75 neurotrophin receptor
PB: phosphate buffer
PBS: phosphate-buffered saline
PC: principal component
PCA: principal component analysis
PF: paraformaldehyde
PI3K: phosphoinositide 3-kinase
PIP2: phosphatidylinositol 4,5-bisphosphate
PirB: paired immunoglobulin-like receptor B
PKC: protein kinase C
PLCγ2: phospholipase C gamma 2
PLIN2: perilipin 2
REML: restricted maximum likelihood
RhoA/ROCK: Ras homolog/Rho-associated coiled-coil-containing protein kinase
RIN: RNA integrity number
RNA: ribonucleic acid
RNA-seq: RNA sequencing
s.c.: subcutaneous
SCI: spinal cord injury
scRNA-seq: single-cell RNA sequencing
SEM: standard error of the mean
SSC-A: side scatter area, flow cytometry
T9: thoracic spinal level 9
TLR: toll-like receptor
TNF: tumor necrosis factor
TREM2: Triggering Receptor Expressed on Myeloid cells 2
TROY: tumor necrosis factor receptor orphan Y
UMAP: uniform manifold approximation and projection
WT: wild-type

---

**Supplemental Figure 1.**
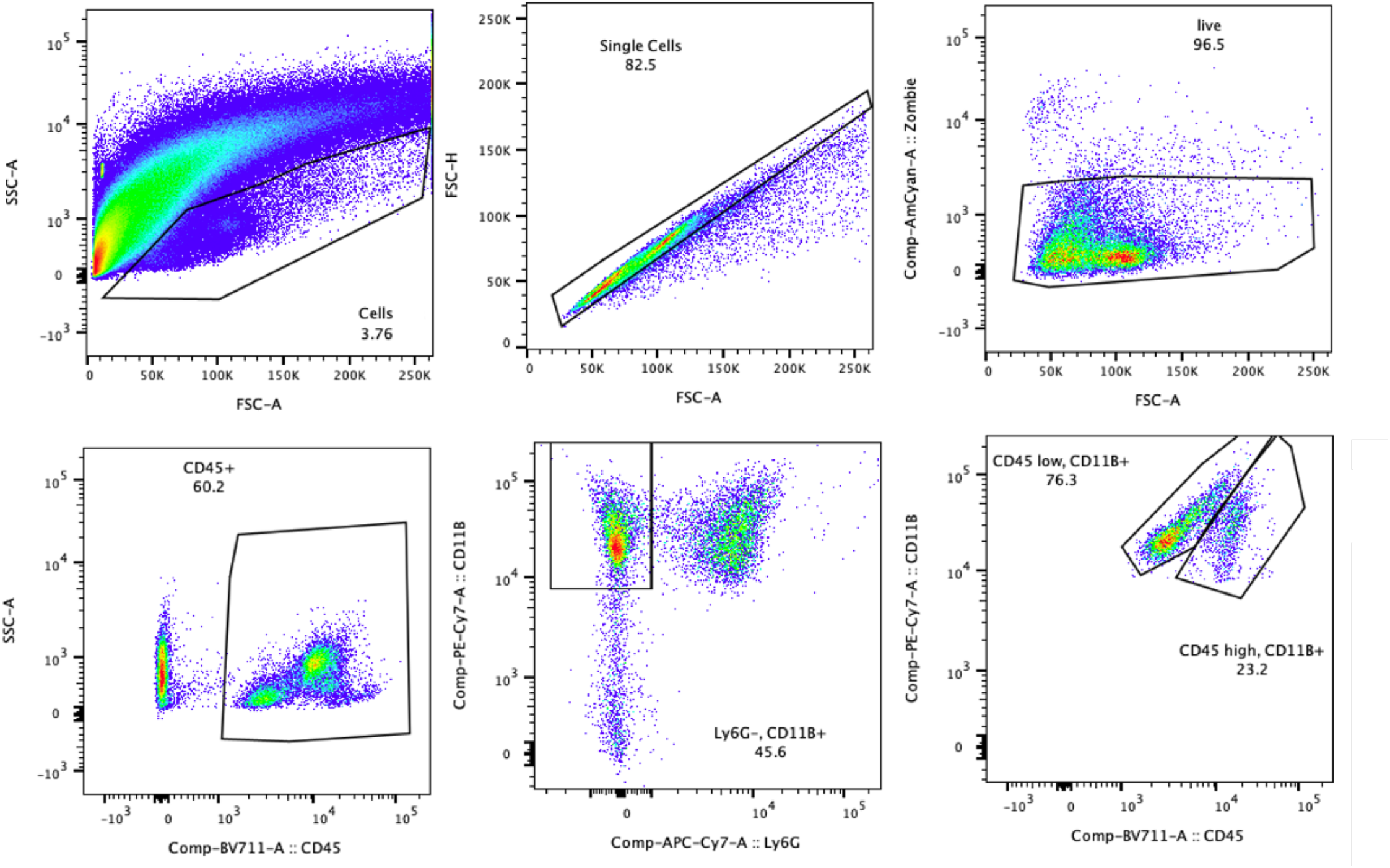
Gating strategy used for flow cytometry at 7 days post Lam or SCI in WT and *Trem2*^KO^ mice.

**Supplemental Figure 2.**
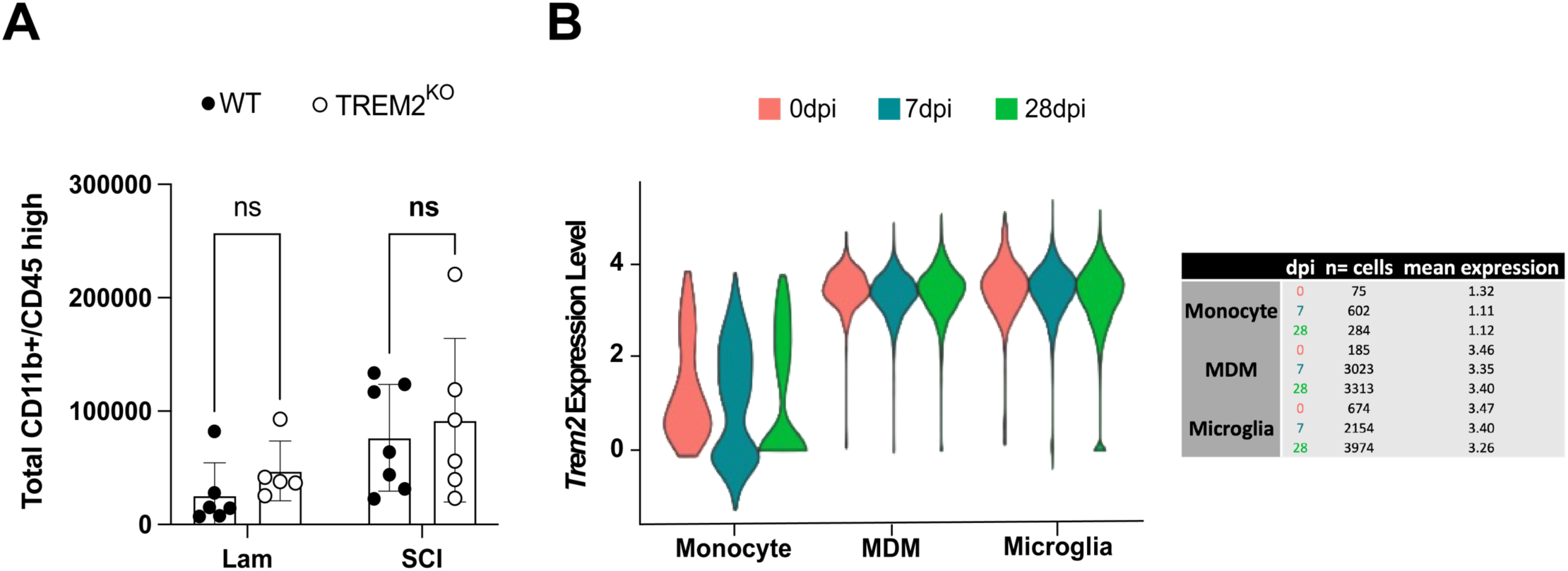
Trem2 expression is lower in peripheral monocytes, which may contribute to the lack of change in the number of Monocyte-Derived Macrophages (MDMs) in the lesion epicenter after SCI. Flow cytometry confirms *Trem2* deficiency does not significantly affect the number of MDMs at the injury epicenter at 7 dpi (A; 2-*way ANOVA p>0.47; n=5-7).* Wild-type (WT) SCI mice had more MDMs, although not significantly different, at the injury epicenter than WT Lam controls (A; asterisk not shown for simplicity; 2-*way ANOVA p=0.07).* Analysis of single-cell RNA sequencing (scRNAseq) data from WT mice (Brennan et al, 2022) demonstrates that circulating monocytes express less *Trem2* than MDMs and microglia at 0, 7, and 28 dpi (B).

**Supplemental Figure 3.**
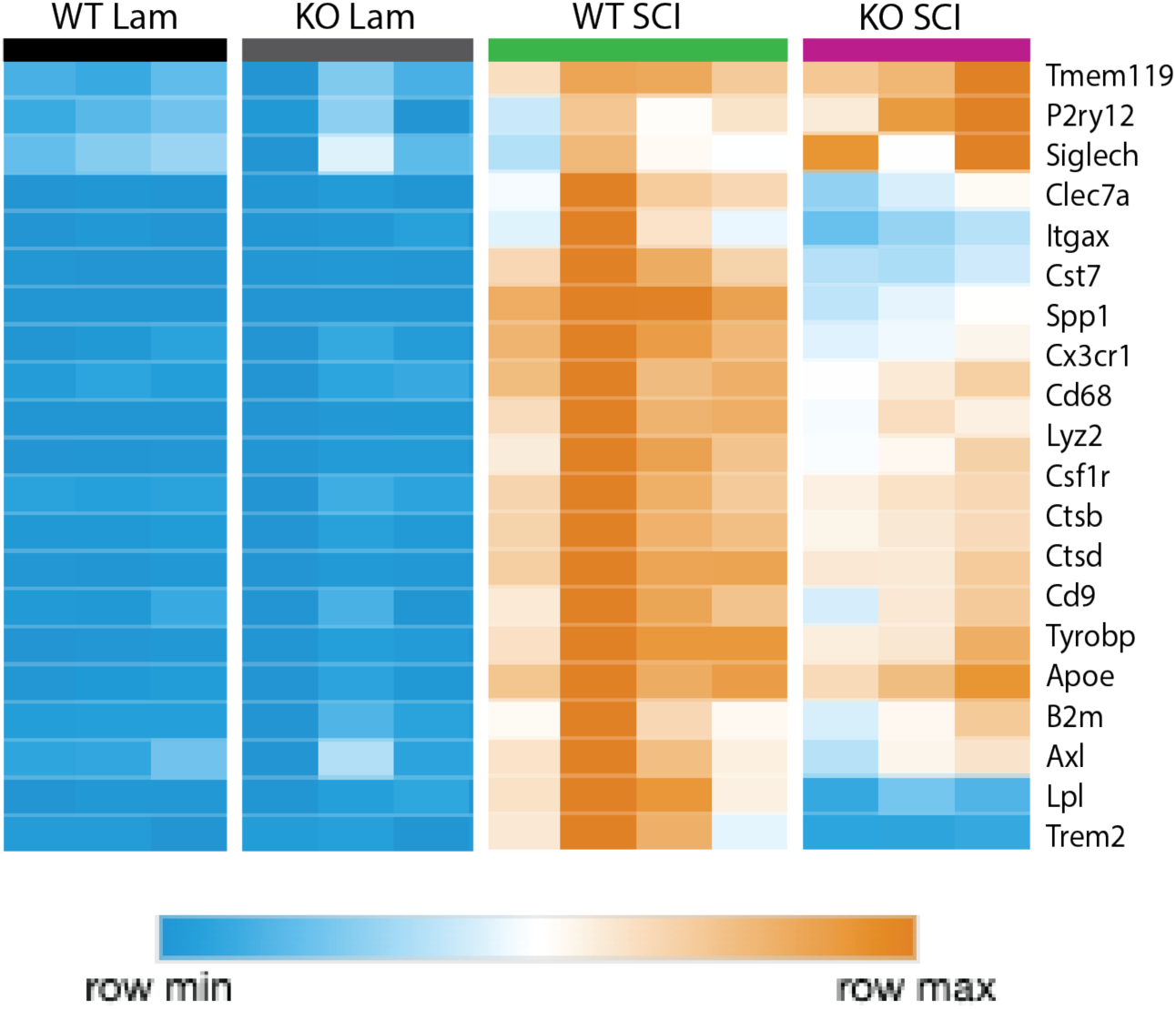
*Trem2*^KO^ mice have reduced expression of genes associated with highly activated Disease-Associated (DAM) microglia. Bulk RNAseq performed in wild-type (WT) and *Trem2*^KO^ mice 7 days post-sham or SCI.

**Supplemental Figure 4.**
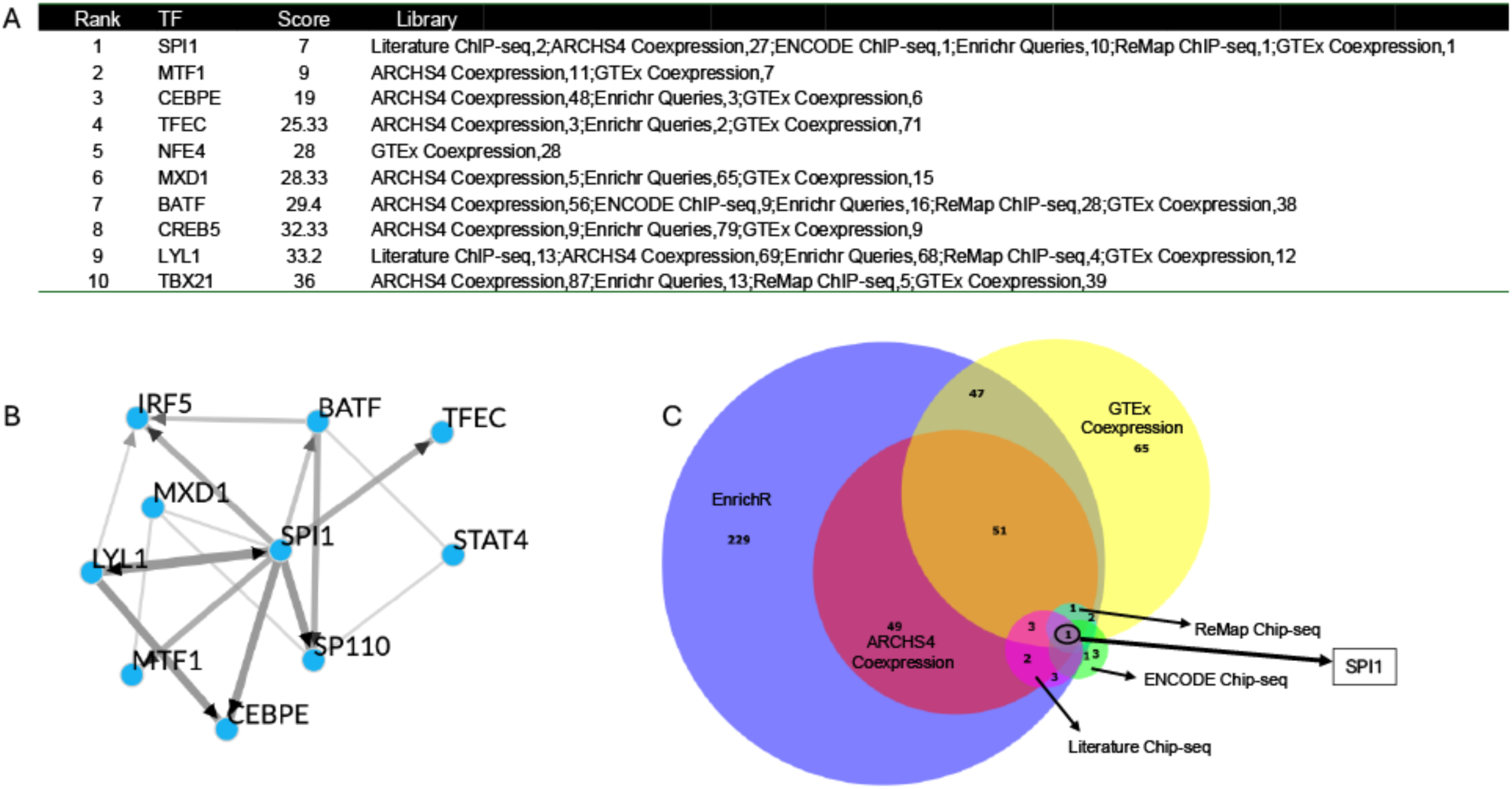
Transcription Factor (TF) SPI1 identified as a candidate regulator of lesion-associated gene expression.

